# AAV-based Retinoic Acid signaling activator promotes cone photoreceptor survival in mouse models of Retinitis Pigmentosa

**DOI:** 10.64898/2026.12.10.773062

**Authors:** Victoria Honnell, Sarah Farid, Rebecca Pfeiffer, Shabnam Majidi, Simon Dang, Ryoji Amamoto

## Abstract

Retinitis pigmentosa is an inherited eye disease of the retina characterized by progressive loss of rod photoreceptors and subsequent degeneration of cone photoreceptors, ultimately leading to severe and irreversible vision loss. Given the genetic heterogeneity of RP, there is a need for gene-agnostic therapeutic strategies that preserve cones, the cells responsible for daytime vision. We previously found that Retinoic Acid (RA) signaling in Muller glia is both necessary and sufficient for cone survival in a mouse model of RP. In the present study, we investigated whether an adeno-associated virus (AAV) encoding a novel RA signaling activator, AAV-RARa-VPR, targeting Muller glia could promote cone survival across genetically distinct mouse models of RP. Intravitreal and subretinal delivery of AAV-RARa-VPR promoted cone survival across multiple mouse models of RP, with pathogenic variants in *Pde6b* or *Rho*. Ultrastructural analyses further revealed preservation of cone pedicle architecture, including synaptic structures. Taken together, our findings demonstrate that targeted activation of RA signaling in Muller glia using AAV-RARa-VPR promotes cone survival in a non-cell-autonomous manner, highlighting its potential as a gene-agnostic therapeutic strategy for RP.

## INTRODUCTION

Retinitis Pigmentosa (RP) is an inherited retinal disease that causes progressive vision loss, affecting nearly 1 in 4000 individuals worldwide^1^. Vision begins in specialized retinal cell types called photoreceptors, which convert light signals to electrical signals for visual processing. There are two types of photoreceptors: rods, which allow for monochrome vision in dim light, and cones, which support daytime color vision and high visual acuity. In patients with RP, these cells progressively degenerate^2^. The initial symptom of disease onset is night blindness due to primary degeneration or dysfunction of rod photoreceptors. Over subsequent years to decades, secondary cone degeneration follows, causing loss of daytime vision and severe visual impairment^1^. This progressive degeneration of cones creates significant quality of life challenges and underscores the need for effective treatment strategies to preserve cone survival and function^3^.

Recently, AAV-based gene therapies used to augment or edit pathogenic variants have become a realistic avenue for treating inherited retinal diseases^4-9^. However, the genetic drivers of RP are vast, with thousands of pathogenic variants identified in over 103 genes^10,11^. Given the diversity of patient genotypes that converge upon the RP phenotype, replacement of individual variants may not be feasible for treating every patient, each of whom may harbor different variants in different genes. Despite diverse genetic causes, many forms of RP converge on a common outcome, the secondary degeneration of cone photoreceptors. However, the molecular and cellular mechanisms underlying secondary cone degeneration in RP are not fully understood. Previous studies using mouse models of RP, in which the disease-causing genes are expressed exclusively in rods rather than cones, have suggested different mechanisms to explain this secondary cone death, including toxicity from the degenerating rods, loss of rod-derived survival factors, immune cell activation, loss of trophic support, and altered metabolism^12-32^. As such, a strategy to prevent secondary cone death in the event of rod death is an attractive avenue for a generalized gene-agnostic RP therapy.

Histological examination of rodent models of RP has revealed a peculiar pattern of cone degeneration – some cones in the peripheral dorsal retina survive long-term despite complete rod loss^33-41^. We recently discovered that RA signaling is activated in dorsal Muller glia, and conditionally removing Aldh1a1, an RA synthesis enzyme, specifically in Muller glia led to exacerbation of cone degeneration in the dorsal periphery^42^. Conversely, exogenous activation of the RA signaling pathway in central Muller glia by *in vivo* electroporation of a constitutively active RA receptor (RARa-VP16) promoted cone survival. These findings indicate that the RA signaling pathway is both necessary and sufficient for cone survival.

In the present study, we developed an AAV-based synthetic RA signaling activator that promotes cone survival in genetically distinct mouse models of RP. Intravitreal or subretinal administration of our AAV in Pde6b-mutant mice prolonged cone survival, with similar neuroprotective effects observed also in Rho-mutant mice. Notably, ultrastructural analyses revealed preserved cone synaptic architecture, including synaptic ribbons in the cone pedicle and intervening bipolar and horizontal cell processes, suggesting that surviving cones retain essential structures for downstream signaling^43^. In contrast, activation of the RA signaling pathway did not improve cone survival in a mouse model of Leber congenital amaurosis, in which the mutated gene is expressed also in cones, suggesting that the neuroprotective effects of our AAV target mechanisms underlying secondary, non-cell-autonomous cone degeneration. Finally, examination of retina from human donors with RP revealed sparse islands of surviving cones in the peripheral retina, providing a potential anatomical correlate for the peripheral visual islands described by patients experiencing advanced stages of RP^34,44-47^. Together, these findings establish synthetic RA pathway activation as a promising gene-agnostic strategy for preserving cone photoreceptors across multiple genetic forms of RP.

## RESULTS

### Development of a novel AAV that drives RA signaling in Muller glia

In both patients and mouse models with RP, rod photoreceptors are the first cell type to degenerate. This is followed by degeneration of cone photoreceptor outer segments, and subsequent loss of the cell body **(Fig. 1A)**^2^. In mice, which lack the macula and fovea, cone degeneration begins in the central retina and progressively extends to the peripheral retina, with dorsal and some ventral cones remaining intact long-term^33-41^. We previously showed that this differential cone survival is mediated by RA signaling in Muller glia, and that RA signaling is both necessary and sufficient for cone survival^42^. Canonically, RA signaling is initiated by the synthesis of RA from all-trans-retinal by Aldh1a1, 2, or 3. RA then translocates to the nucleus to bind retinoic acid receptors (RARs), which form heterodimers with retinoid X receptors (RXRs) at Retinoic Acid Response Elements (RAREs) throughout the genome. This interaction recruits transcriptional coactivators, thereby inducing expression of RA target genes **(Fig. 1B)**^48^. We showed that conditionally knocking out Aldh1a1 in Muller glia leads to loss of dorsal cones, while ectopic overexpression of an RA signaling activator (RARa-VP16) by *in vivo* electroporation leads to cone survival **(Fig. 1C)**^42^. Herein, we designed an AAV-based gene therapy that drives RA signaling in Muller glia to promote cone survival in mouse models of RP.

**Figure 1:**
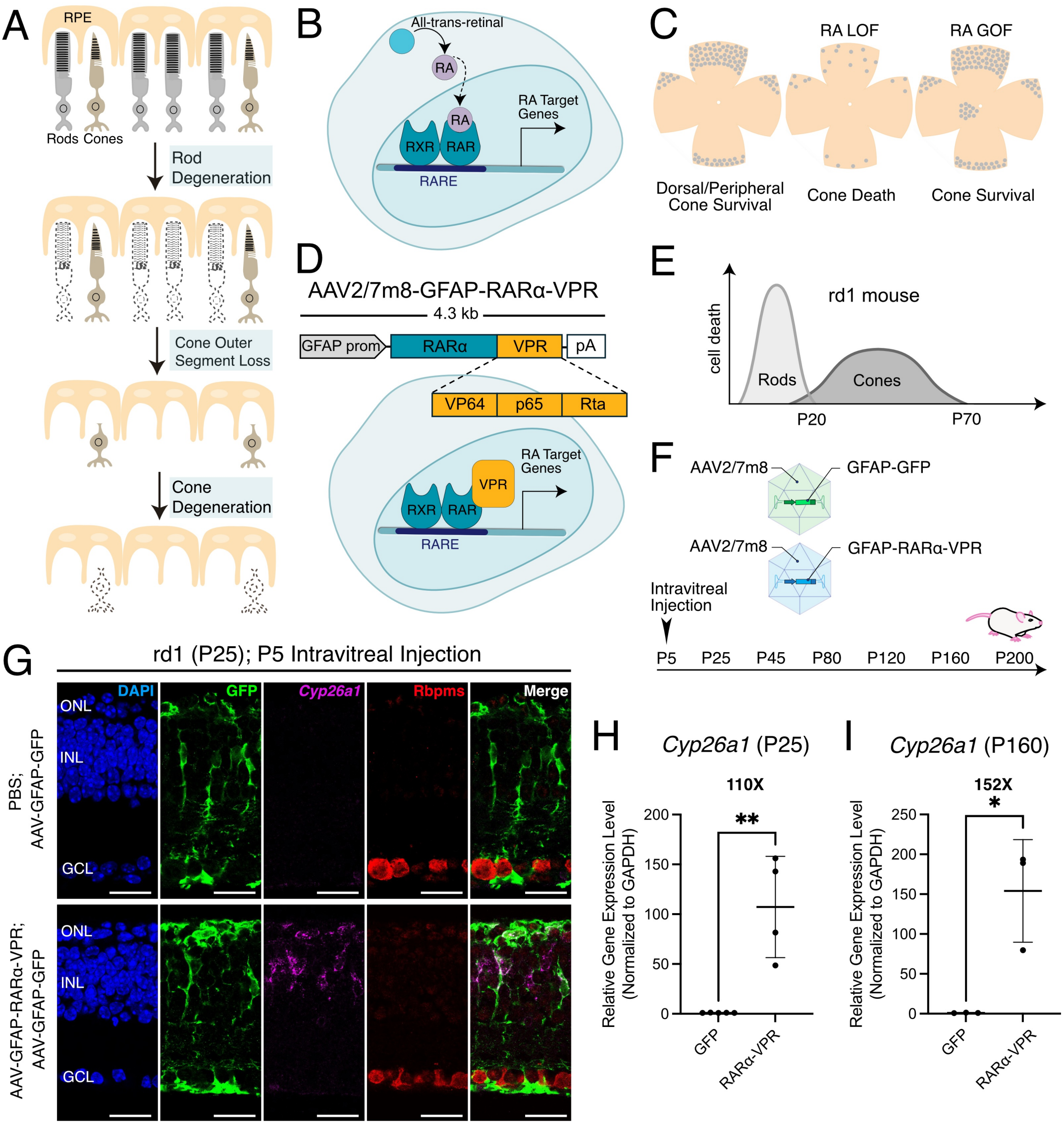
Development of AAV2/7m8-GFAP-RARa-VPR to activate RA signaling. (**A**) Schematic displaying the cellular progression of photoreceptor degeneration in mouse models of RP. (**B**) Schematic of the canonical RA signaling pathway. (**C**) Schematic of retinal flatmounts (beige) and surviving cones (gray) in loss-of-function (LOF) and gain-of-function (GOF) experiments. (**D**) AAV-RARa-VPR vector design and mechanism of action. (**E**) Degeneration kinetics of rods and cones in the rd1 mouse. (**F**) Experimental timeline for rd1 mice. Mice receive an intravitreal injection at P5 of either AAV-RARa-VPR and AAV-GFAP-GFP (blue) or PBS and AAV-GFAP-GFP (green). Retinas are collected for analysis at the displayed intervals. (**G**) Retinal section immunofluorescence and FISH with antibodies/probes/dyes against DAPI (blue), GFP (green), *Cyp26a1* (magenta), and Rbpms (red) from AAV-treated retinas collected at P25. (**H-I**) Column scatter plot displaying relative expression of *Cyp26a1* in AAV-GFAP-GFP-and AAV-RARa-VPR-treated rd1 retinas at P25 (H) or P160 (I), measured by qRT-PCR and normalized to *Gapdh* (~110-fold induction) (unpaired two-tailed *t*-test, \*\**P<*0.01, \**P<*0.05). Data are presented as mean *±*SD, with individual dots representing biological replicates. Scale bar: 20 *µ*m.

We created a synthetic RA signaling activator by fusing RARa to the robust transcriptional activator VPR (VP64, p65, Rta), enabling constitutive activation of RA target genes independent of RA ligand binding **(Fig. 1D)**^49^. The GFAP promoter was used to drive the expression of RARa-VPR in Muller glia (and potentially astrocytes), and the resulting AAV plasmid (AAV-GFAP-RARa-VPR) was packaged into an AAV2/7m8 capsid, suitable for crossing the Inner Limiting Membrane in rodents and non-human primates when injected intravitreally^50,51^. We selected an intravitreal delivery method for AAV2/7m8 to facilitate the widespread transduction of Muller glia without retinal detachment. As a proof-of-principle, we used the rd1 mouse model of RP, which harbors a mutation in Pde6b and exhibit rapid rod degeneration starting at P10, followed by secondary cone degeneration at P20 **(Fig. 1E)**. To determine whether intravitreal injection of AAV2/7m8-GFAP-RARa-VPR activates the RA signaling pathway in Muller glia, we injected the experimental AAV-RARa-VPR (half AAV2/7m8-GFAP-RARa-VPR (8.7 x 10^9^ vg), half AAV2/7m8-GFAP-GFP (9.65 x 10^9^ vg) or control AAV-GFP vector (half AAV2/7m8-GFAP-GFP, half PBS) into rd1 mice at P5 and collected retinas for analysis between P20 and P200 **(Fig. 1F)**. The P5 time point was chosen because most of the central Muller glia have developed by P5 and because sufficient transgene expression is reached one to two weeks after injection, before the onset of cone degeneration at P20. To determine whether RA signaling was activated in Muller glia, we first visualized the expression of the RA-target gene, *Cyp26a1*, by SABER FISH^52-54^. Across biological replicates, *Cyp26a1* puncta were confined to the cells of the Inner Nuclear Layer (INL), in which Muller glia reside, of mice treated with AAV-RARa-VPR and were not observed in that of AAV-GFP littermate controls **(Fig. 1G)**. To further evaluate RA pathway activation, whole retinas were harvested at P25 for qRT-PCR. AAV-RARa-VPR injection led to a 110-fold increase in relative gene expression of *Cyp26a1* in AAV-RARa-VPR-treated retinas compared to AAV-GFP littermate controls **(Fig. 1H)**. This increase in relative gene expression was observed even at P160, suggesting that AAV-RARa-VPR maintains long-term activation of RA target genes **(Fig. 1I, Fig. S1)**. These results indicate that an intravitreal injection of AAV-RARa-VPR induces long-term RA pathway activation.

### AAV-RARa-VPR promotes cone survival across genetically distinct mouse models of RP

To assess the effect of the AAV-based synthetic RA signaling activator on cone survival, rd1 retinas intravitreally injected with AAV-RARa-VPR or AAV-GFP were harvested between P25 and P200 for flatmount immunofluorescence with antibodies against Cone Arrestin (CAR; also known as Arr3) and GFP. Only retinas with robust GFP expression, indicating a successful injection, were collected for analyses. As expected from an intravitreal injection at this time point, GFP fluorescence was widespread throughout the retina **(Fig. 2A)**. Flatmount images from mice treated with the AAV-GFP control vector displayed a loss of CAR-positive cells in the central retina at P80, as is expected in a degenerative RP model at this time point. In contrast, the retinas from littermates treated with the AAV-RARa-VPR experimental construct contained an abundance of CAR-positive cells **(Fig. 2A)**. Central cones were then quantified by a blinded investigator, where we observed a significant increase in central cone survival in AAV-RARa-VPR-treated retinas compared to AAV-GFP-treated control retinas, from P45 through P200 **(Fig. 2B)**. These results indicate that intravitreal injection of AAV-RARa-VPR promotes central cone survival in rd1 mice.

**Figure 2:**
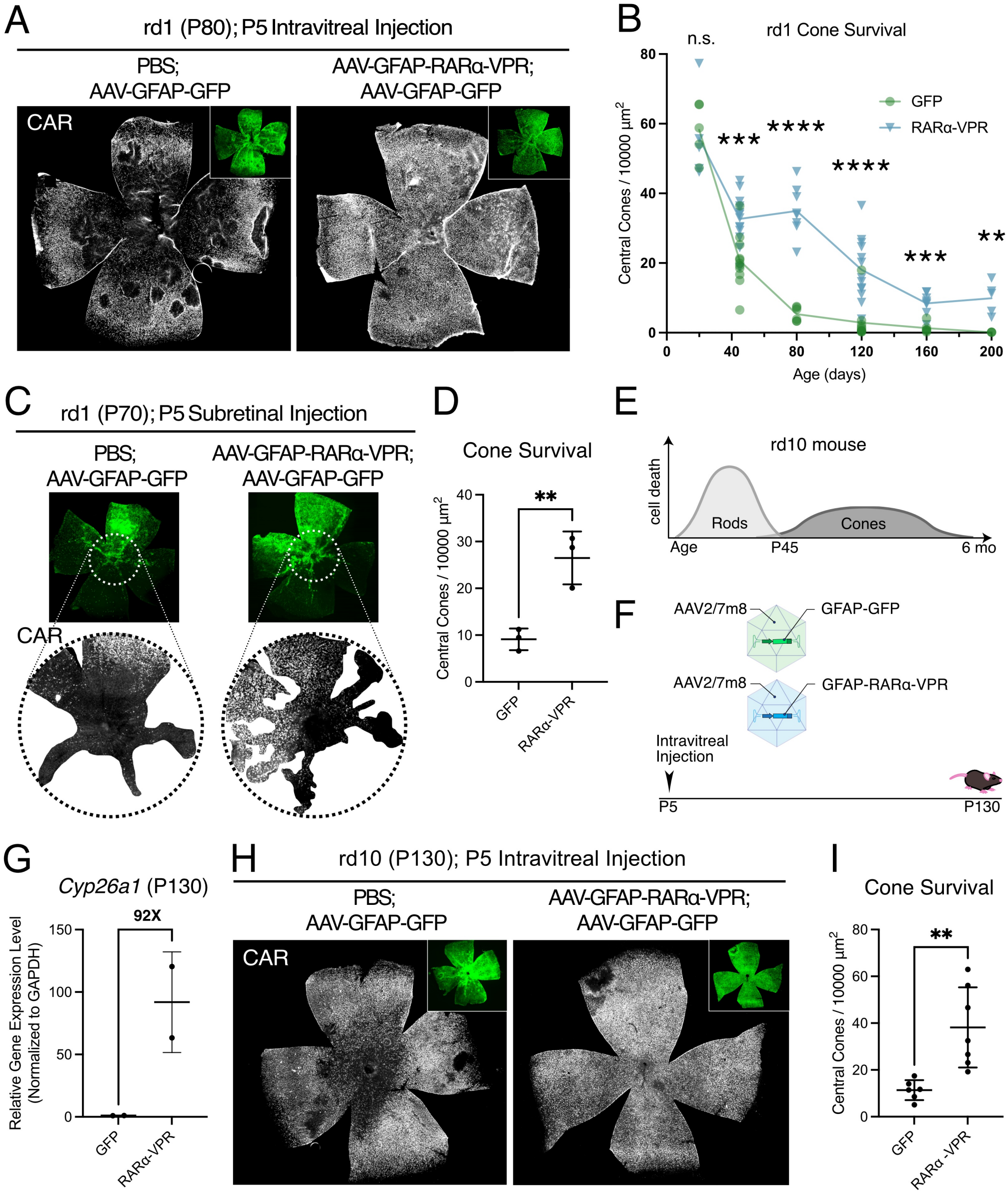
AAV-RARa-VPR preserves cones in *Pde6b* mutant mouse models of RP. (**A**) Representative retinal flatmount immunofluorescence images from rd1 mice intravitreally injected at P5 with AAV-GFAP-GFP (left) or AAV-RARa-VPR (right) at P80 with antibodies against CAR (white) and GFP (inset; green). (**B**) Quantification of central cone density in retinas injected with AAV-RARa-VPR (blue) or AAV-GFAP-GFP (green) at P20, P45, P80, P120, P160, and P200. Statistical significance was determined using two-way ANOVA and Tukey’s multiple comparisons test (n = 3-14 mice per treatment group per timepoint; \*\**P <* 0.01, \*\*\**P <* 0.001, \*\*\*\**P <* 0.0001, n.s., not significant). (**C**) Immunostaining of P70 retinal flatmounts subretinally injected with AAV-GFAP-GFP (left) or AAV-RARa-VPR (right). Central retinas were sampled (white dotted circles) and regions with robust GFP expression were used to quantify CAR-positive cells (black dotted circles). (**D**) Quantification of central cone density in retinas subretinally injected with AAV-RARa-VPR or AAV-GFAP-GFP at P70 (unpaired two-tailed *t*-test, \*\**P<*0.01). (**E**) Schematic of photoreceptor degeneration kinetics in the rd10 mouse. (**F**) Experimental timeline for rd10 mice. Mice receive an intravitreal injection at P5 of either AAV-RARa-VPR and AAV-GFAP-GFP (blue) or PBS and AAV-GFAP-GFP (green). Retinas are collected for analysis between P130 and P150. (**G**) Column scatter plot displaying relative expression of *Cyp26a1* in AAV-GFAP-GFP-and AAV-RARa-VPR-treated rd10 retinas at P130, measured by qRT-PCR and normalized to *Gapdh* (~92-fold induction). (**H**) Representative retinal flatmount immunofluorescence images from rd10 mice intravitreally injected at P5 with AAV-GFAP-GFP (left) or AAV-RARa-VPR (right) at P130 with antibodies against CAR (white) and GFP (green). (**I**) Quantification of central cone density in retinas injected with AAV-RARa-VPR or AAV-GFAP-GFP at P42. Statistical significance was determined using unpaired two-tailed t-test (n = 6-7 mice per treatment group; unpaired two-tailed *t*test, \*\**P<*0.01). Data are presented as mean *±*SD, with individual dots or triangles representing biological replicates.

Given that the target cell type here is the Muller glia, we sought to determine whether subretinal injection is another suitable delivery route for AAV-RARa-VPR, especially because subretinal delivery of AAV gene therapy is already clinically proven^4,6,9^. To this end, rd1 mice were given a subretinal injection of AAV-RARa-VPR or AAV-GFP at P5, and retinas were collected at P75 for flatmount immunofluorescence. **(Fig. 2C)**. Since subretinal injections create a localized pocket of virus in the subretinal space, widespread GFP expression is not expected with this injection route^55^. Therefore, regions of the retina with robust GFP expression, an indication of successful transduction, were quantified for CAR-positive cells by a blinded investigator. A subretinal injection with AAV-RARa-VPR preserved more cones in the central retina compared to AAV-GFP littermates **(Fig. 2D)**. Together, these results suggest that AAV-RARa-VPR promotes cone survival in rd1 mice using either intravitreal or subretinal injection routes.

We then examined the effect of AAV-RARa-VPR in a different genetic model of RP, the rd10 mouse. While both rd1 and rd10 harbor autosomal recessive mutations in *Pde6b*, retinal degeneration in the rd10 mouse is slower, beginning at P15 after most of retinal development has concluded **(Fig. 2E)**^56^. To examine the effect of AAV-RARa-VPR on cone survival in rd10 mice, we performed an intravitreal injection of the experimental or control AAV at P5 and collected the retinas between P130 and P150, when cone degeneration is underway **(Fig. 2F)**^57,58^. We observed a 92-fold increase in the relative gene expression level for *Cyp26a1*, suggesting that activation of the RA signaling pathway is maintained through P130 in this model **(Fig. 2G)**. Upon quantifying central CAR-positive cells in retinal flatmounts, we found that there is an increase in cones in mice treated with AAV-RARa-VPR compared to the AAV-GFP control **(Fig. 2H, I)**.

Having demonstrated that AAV-RARa-VPR promotes cone survival in two *Pde6b*-associated models of RP, we next investigated whether its protective effects extend to a genetically distinct mouse model carrying a G188R mutation(s) in Rhodopsin^59^. The *Rho*^G188R^ mutation causes incomplete folding of Rhodopsin, leading to rapid rod degeneration, with accelerated degeneration in homozygous (*Rho*^G188R/G188R^) mice compared to heterozygous (*Rho*^G188R/+^) counterparts. Both genotypes were used in this study because *Rho*^G188R/G188R^ provides a rapid model to conduct degeneration experiments and *Rho*^G188R/+^ reflects the autosomal dominant inheritance pattern of G188R-associated RP in human patients. To establish an appropriate endpoint for evaluating cone survival in the *Rho*^G188R/G188R^ mice, we collected retinas between P28 and P42 at seven-day intervals and quantified CAR-positive cells in retinal flatmounts. Central cone loss was observed at P42, which was therefore selected as the experimental endpoint **(Fig. S2)**.

We intravitreally injected AAV-RARa-VPR or AAV-GFP into *Rho*^G188R/G188R^ and *Rho*^G188R/+^ mice at P5. Retinas were collected at P42 for *Rho*^G188R/G188R^ and P285 for *Rho*^G188R/+^ to account for the differences in degeneration kinetics. We observed an increase in central cone survival in mice treated with AAV-RARa-VPR compared with AAV-GFP for both *Rho*^G188R/G188R^ and *Rho*^G188R/+^ **(Fig. 3A-D)**. Together, these results indicate that AAV-RARa-VPR promotes central cone survival across multiple genetically distinct models of RP, harboring mutations in both *Pde6b* and *Rho* genes.

**Figure 3:**
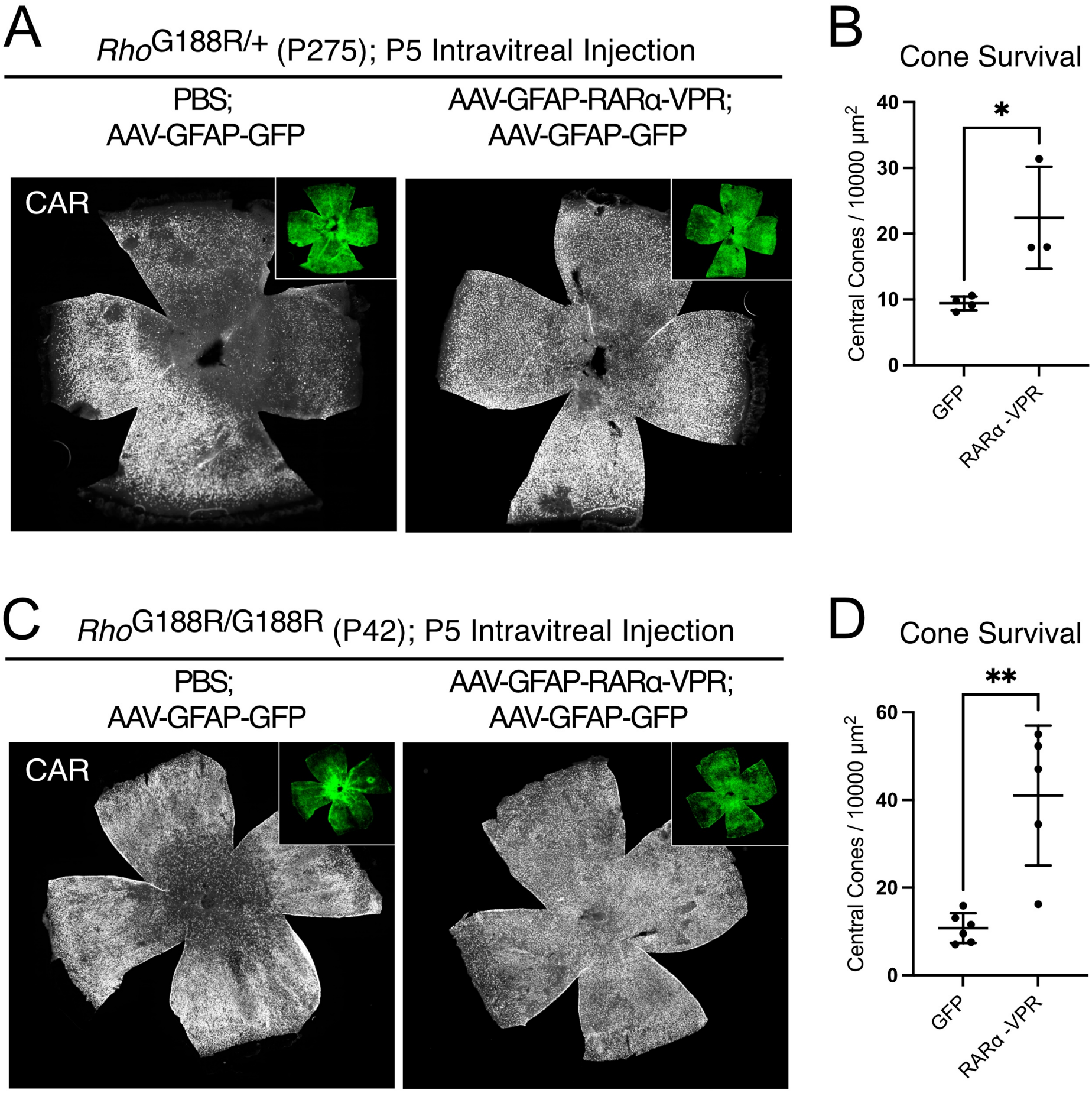
AAV-RARa-VPR preserves cones in a *Rhodopsin* mutant mouse model of RP. (**A**) Representative retinal flatmount immunofluorescence images from *Rho*^G188R/+^ mice intravitreally injected at P5 with AAV-GFAP-GFP (left) or AAV-RARa-VPR (right) at P275 with antibodies against CAR (white) and GFP (green). (**B**) Quantification of central cone density in retinas injected with AAV-RARa-VPR or AAV-GFAP-GFP at P275. Statistical significance was determined using unpaired two-tailed *t*-test (n = 3-4 mice per treatment group; \**P<*0.05). (**C**) Representative retinal flatmount immunofluorescence images from *Rho*^G188R/G188R^ mice intravitreally injected at P5 with AAV-GFAP-GFP (left) or AAV-RARa-VPR (right) at P42 with antibodies against CAR (white) and GFP (green). (**D**) Quantification of central cone density in retinas injected with AAV-RARa-VPR or AAV-GFAP-GFP at P42. Statistical significance was determined using unpaired two-tailed *t*-test (n = 5-6 mice per treatment group (unpaired two-tailed *t*-test, \*\**P<*0.01). Data are presented as mean *±*SD, with individual dots representing biological replicates.

### Cone synapse morphology is preserved in AAV-RARa-VPR-treated mice

Cone photoreceptor function requires specialized cellular structures: the outer segments, which house the phototransduction machinery, and the cone pedicles, which transmit visual signals to downstream bipolar and horizontal cells. Within the outer segments are opsins, which facilitate phototransduction. We first sought to determine whether central cones preserved by AAV-RARa-VPR-VPR retained opsin and the outer segment structure. Retinal sections from adult wild-type C57BL/B mice and P80 rd1 mice treated with AAV-RARa-VPR were immunostained for S-opsin, a cone photopigment localized to the outer segments of short-wavelength/blue-UV cones. In the wildtype positive control, S-opsin was localized to the outer segments of CAR-positive cones, as expected **(Figure 4A)**. In the AAV-RARa-VPR-treated rd1 retinas, S-opsin was localized to the cell bodies of CAR-positive cells, indicating that, while the surviving cones continued to express S-opsin, the outer segment structure was absent **(Fig. 4B)**.

**Figure 4:**
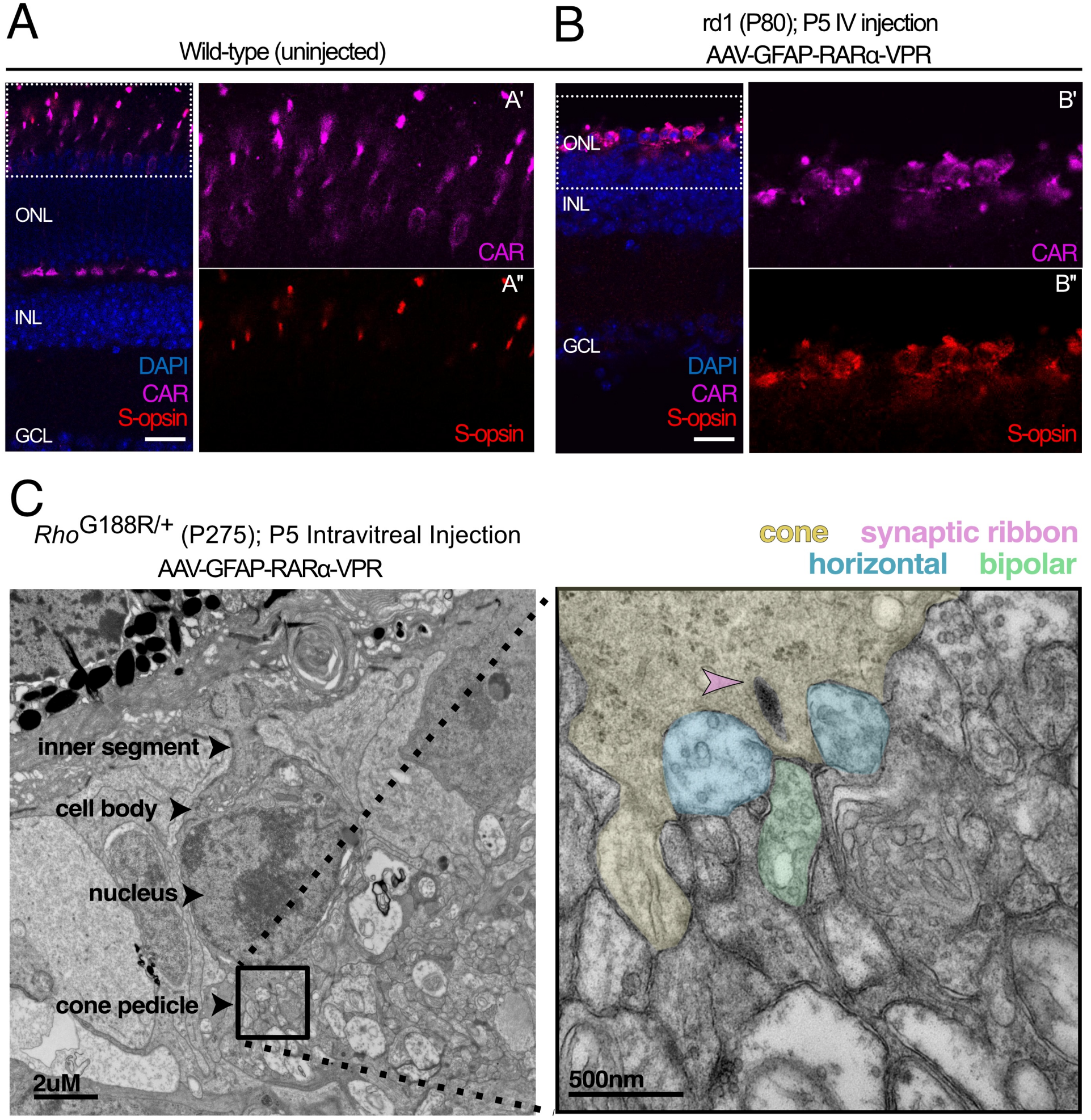
Cone pedicle morphology is preserved in AAV-RARa-VPR-treated mice. (**A-B**) Retinal section immunofluorescence of the central retina with antibodies/dyes against DAPI (blue), CAR (A’, B’ insets, magenta), and S-opsin (A’ ’, B’ ’ insets, red) from 8-week-old untreated CD1 mice (A) and P80 rd1 AAV-RARa-VPR-treated mice (B). (**C**) TEM images of cone pedicle ultrastructure in AAV-RARa-VPR-treated *Rho*^G188R/+^ mice (left; scale bar: 2 *µ*m). Pseudocoloring displays the cone pedicle (yellow), synaptic ribbon (pink arrow), horizontal cell process (blue), and bipolar cell dendrites (green). Scale bar: 20 *µ*m (A-B); 500 nm (C).

We then determined whether preserved cones retain their synaptic architecture by examining the cone pedicles, specialized terminals that form synapses with bipolar and horizontal cells. Transmission electron microscopy (TEM) was performed on the central retinas of P285 AAV-RARa-VPR-treated *Rho*^G188R/+^ mice, adjacent to the optic nerve head. Across four biological replicates, we identified perinuclear cone pedicles with intervening processes ultrastructurally consistent with those of bipolar cell dendrites and horizontal cell processes. Synaptic ribbons within the cone pedicles were also observed **(Fig. 4D)**. AAV-GFP-treated cone pedicles were not examined due to the absence of central cones. Taken together, these results suggest that cones preserved by AAV-RARa-VPR-VPR lack the outer segment, but may retain essential features of their synaptic terminals for communication with downstream retinal interneurons.

### AAV-RARa-VPR-VPR does not promote cone survival in a mouse model of Leber congenital amaurosis

Our findings thus far demonstrate that AAV-RARa-VPR promotes cone survival in mouse models of RP in which the mutated gene is solely expressed in rods. To determine whether AAV-RARa-VPR-mediated neuroprotection extends to models in which the disease-causing mutant gene is also expressed in cones, we examined the *Nmnat1*^V9M/V9M^ mouse model of Leber congenital amaurosis (LCA). To determine whether AAV-RARa-VPR promotes cone survival in the *Nmnat1*^V9M/V9M^ model, mice received an intravitreal injection of AAV-RARa-VPR or AAV-GFP at P5, prior to the onset of photoreceptor degeneration. Retinas were collected at P45, immunostained with an antibody against CAR, and quantified by a blinded investigator **(Fig. 5A)**. In contrast to the protective effects observed in mouse models of secondary cone degeneration, there was no significant increase in the number of CAR-positive cells in AAV-RARa-VPR-treated retinas compared to the AAV-GFP-treated controls **(Fig. 5B)**. These findings suggest that AAV-RARa-VPR protects cones against secondary, but not primary, degeneration.

**Figure 5:**
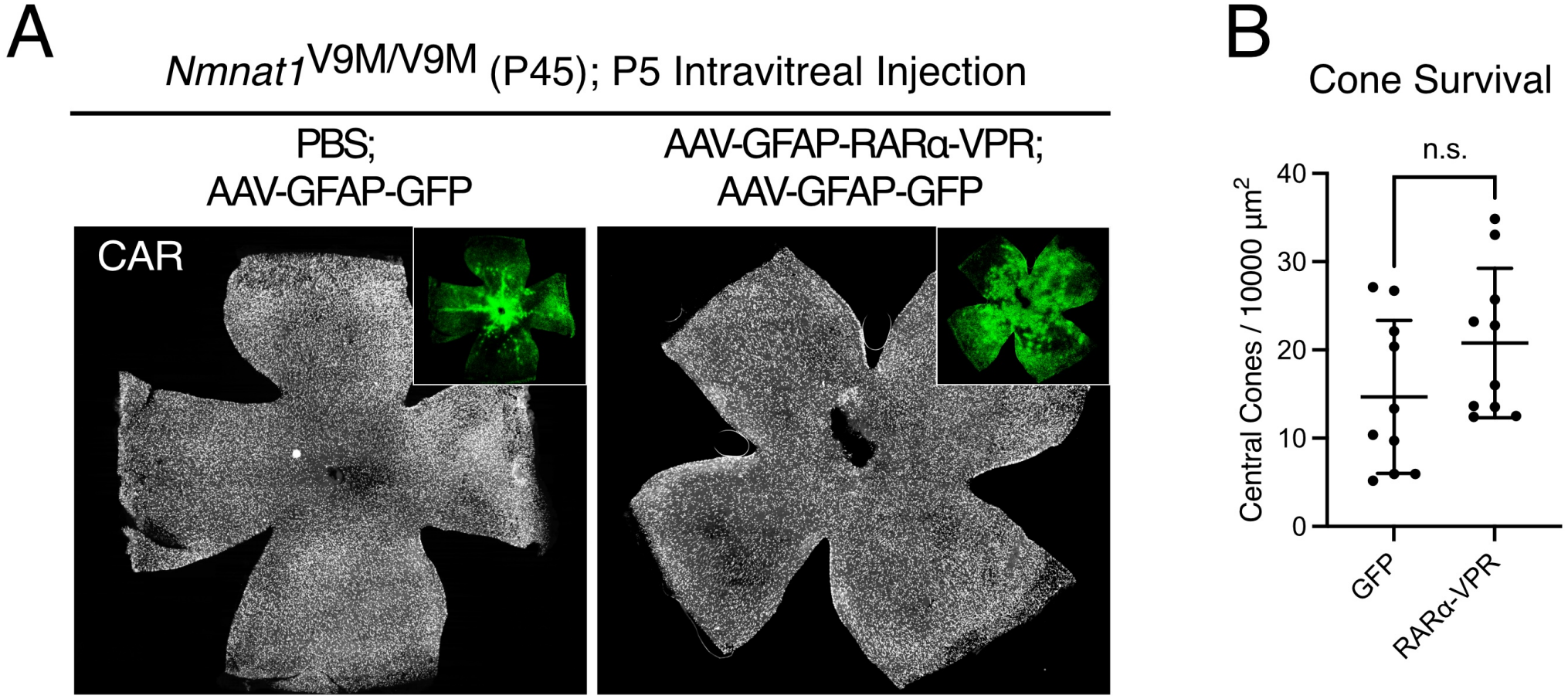
AAV-RARa-VPR does not preserve cones in an *Nmnat1* mutant mouse model of LCA with primary cone degeneration. (**A**) Representative retinal flatmount immunofluorescence images from *Nmnat1*^V9M/V9M^ mice intravitreally injected at P5 with AAV-GFAP-GFP (left) or AAV-RARa-VPR (right) at P45 with antibodies against CAR (white) and GFP (green). (**B**) Quantification of central cone density in retinas injected with AAV-RARa-VPR or AAV-GFAP-GFP at P45. Statistical significance was determined using unpaired two-tailed *t*-test (n = 10 mice per treatment group; n.s.,not significant).

### Discrete islands of peripheral cone survival in human RP

Some patients with RP report spatially restricted regions of peripheral vision described as “visual islands”^34,44^. We have previously shown that *ALDH1A1* expression is enriched in the peripheral human retina^42^. However, given the scarcity of post-mortem whole retinas from patients with RP, it has been difficult to determine the spatial distribution of surviving cones in the late stages of RP. Here, we obtained a postmortem whole neural retina (with RPE removed) from a 92-year old female donor with a confirmed diagnosis of RP and documented legal blindness **(Fig. 6A)**. Flatmount immunofluorescence with an antibody against human CAR revealed robust CAR labeling in the central retina, potentially representing the fovea, and densely packed surviving cones **(Fig. 6B’, C)**. The majority of the periphery did not display CAR staining **(Fig. 6B’ ‘, D)**. However, sparse clusters of CAR-positive cells were observed in the peripheral retina **(Fig. 6B’ ’ ’, E)**. Unfortunately, premortem visual field maps were unavailable for this donor, precluding a direct correlation of the clusters of surviving cones and residual visual function. Together, these data suggest that despite extensive cone degeneration, discrete populations of cones can persist in the peripheral retina in patients with advanced RP.

**Figure 6:**
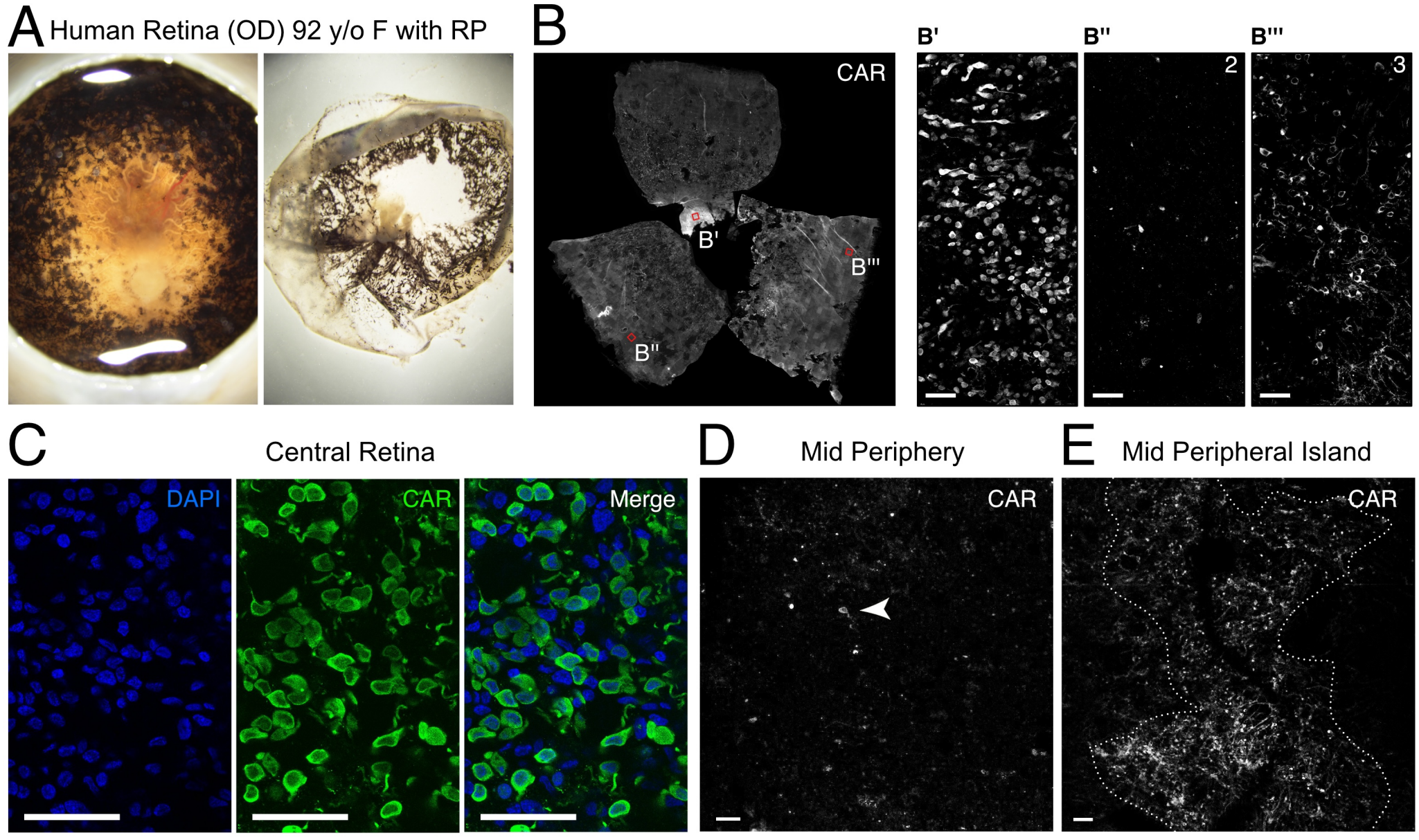
Peripheral islands of cones are present in a human retina with RP. (**A**) Retina from a 92-year-old female with diagnosed RP (left) and neural retina isolated from the RPE (right). (**B**) Flatmount immunofluorescence with an antibody against CAR (white). Cones are abundant in the central retina (B’) but sparse in the peripheral retina (B’ ’), with occasional islands of cones (B’ ’ ’). (**C**) Representative retinal flatmount immunofluorescence images of the cone-rich central retina with an antibody against CAR (green) and DAPI (blue). (**D-E**) Representative retinal flatmount immunofluorescence images of the of the mid-periphery with an antibody against CAR (white). Cones were sparse in the mid-peripheral retina (D, arrow). Occasional islands of cones were observed (E). Scale bars: 50 *µ*m.

## DISCUSSION

This study builds on our recent work which found that RA signaling by Muller glia is both necessary and sufficient for cone survival in rd1 mice^42^. Here, we extend these findings by developing a novel AAV-based synthetic RA signaling activator in Muller glia that promotes cone survival in genetically distinct mouse models of RP. Central cone survival was observed in both Pde6b- and Rho-mutant mouse models, suggesting that the neuroprotective effects of AAV-RARa-VPR are potentially gene-agnostic. The neuroprotective effects were observed following both intravitreal and subretinal injection routes, highlighting the flexibility of AAV-RARa-VPR delivery for potential therapeutic intervention. Importantly, cone survival was not observed in a mouse model of LCA (Nmnat1^V9M^), in which cones are directly affected by the underlying genetic mutation. This suggests that AAV-RARa-VPR is suited for preventing secondary cone degeneration.

The effects of RA signaling during degeneration have been examined in other retinal cell types. Notably, previous studies demonstrated that increased RA signaling in retinal ganglion cells drives their hyperactivity during retinal degeneration, compromising light detection and functional vision in mice^60-62^. Suppressing this activity during degeneration improves signaling activity from rods^63^. More recently, RA signaling has been implicated in the functional remodeling of bipolar cells, resulting in reduced synaptic output and aberrant transmission of visual information to the downstream retinal ganglion cells^64,65^. These data, together with our findings, suggest that the effects of RA signaling in the degenerating retina could be cell-type specific. Importantly, AAV-RARa-VPR is designed to selectively target RA pathway activation in Muller glia, and we did not detect expression of the RA target gene *Cyp26a1* in the retinal ganglion cells following RNA FISH. Deleterious effects resulting from constitutive activation of RA signaling in Muller glia and the possible indirect effects on retinal interneurons, and ultimately retinal ganglion cell activity, warrant further experimental evaluation.

While AAV-RARa-VPR prolonged central cone survival, outer segments were not observed at the later time points examined. Therefore, preserving fully functional cones may require a 2-step approach: first to protect the cone cell bodies and second to preserve or regenerate the outer segments. Prior studies have demonstrated that inhibition of histone deacetylase 6 (HDAC6) preserves outer segment morphology in models of RP; however, the cells ultimately degenerate^66-68^. Considering that AAV-RARa-VPR treatment prolongs cone cell body survival, delivering an HDAC6i prior to outer segment degeneration could support the long-term preservation and integrity of photoreceptor morphology. Importantly, ultrastructural analyses of surviving cone pedicles revealed the presence of synaptic ribbons and intervening bipolar and horizontal cell processes, suggesting that the synaptic architecture of surviving cones is preserved despite degeneration of the outer segment. The retention of these cone pedicles raises the possibility that surviving cones maintain the ability to transmit visual information to downstream retinal neurons. Consistent with the absence of cone outer segments, preliminary visual assessments of AAV-RARa-VPR-treated mice by optomotor response (OMR) and electroretinography (ERG) testing did not reveal improved visual function compared to AAV-GFP littermates. However, given that ERG measures the total electrical response of the retina and OMR measures a behavioral response to a moving pattern, these assays may lack the sensitivity to detect residual light responses from surviving cones in the central retina. Importantly, it has been demonstrated that cones lacking outer segments are still light-sensitive and can transmit visual information to downstream retinal neurons^58,69^. Previous studies have used a multielectrode array (MEA) in rd10 mice and found that light-evoked responses in retinal ganglion cells can persist despite photoreceptor degeneration. Thus, MEA recordings of AAV-RARa-VPR-treated retinas could provide a more sensitive assessment of cone responses that are not readily detectable by conventional ERG or OMR.

Even in the absence of an outer segment, the preservation of cone cell bodies and their synaptic architecture has considerable therapeutic value. Previous work has demonstrated that, in mouse models of RP, surviving cones lacking an outer segment can be made photosensitive^70,71^. Genetic activation of surviving cones using halorhodopsin, a light-driven chloride pump, restored visually guided behaviors as assessed by light aversion and OMR assays. These results suggest that the integrity of the cone pedicle and downstream connecting neurons is intact. Clinical feasibility of optogenetic approaches has recently been demonstrated in human patients with RP^72,73^. In the PIONEER clinical trial (NCT03326336), intravitreal injection of an AAV encoding ChrimsonR along with light-stimulating goggles enabled partial visual recovery and light sensitivity in patients with advanced RP. Since this study targeted RGCs, it bypasses much of the visual processing that normally occurs within endogenous retinal circuitry. Optogenetic activation of photoreceptors, in contrast, offers the advantage of using light-evoked responses at the initial stage of the visual processing cascade, allowing the existing retinal circuitry to perform its nuanced processing capabilities. By prolonging cone survival, AAV-RARa-VPR may provide additional cellular substrate with intact downstream connections for cone-directed optogenetic activation.

Considering the multifaceted nature of secondary cone degeneration in RP, targeting multiple cellular processes could be required for cone survival. Several other gene-agnostic therapeutic strategies that aim to preserve photoreceptors and their function are currently in clinical trials. Among these is SPVN06, an AAV-based gene therapy that delivers rod-derived cone viability factor (RdCVF) and its longer isoform, RdCVFL, in patients with rod-cone dystrophy^74,75^. Similarly, currently ongoing is also a phase III clinical trial for the antioxidant N-acetylcysteine (NAC), which has demonstrated improvements in cone-mediated vision in patients with RP and Usher Syndrome^76^. Another gene-agnostic approach in a phase III clinical trial is OCU400, which uses an AAV to express NR2E3^77^. Since the cause of secondary cone degeneration is likely multifaceted, it will be important to determine whether AAV-RARa-VPR can be used in combination with these other strategies to enhance both survival and function of cone photoreceptors.

An important consideration for clinical translation of AAV-RARa-VPR is the efficiency of vector-mediated transduction of human Muller glia. AAV2/7m8 was developed to enhance retinal transduction following intravitreal delivery in mice and has been shown to transduce Muller glia in human retinal explants as well as in nonhuman primates, supporting its translational potential^50,78^. However, anatomical differences between mice and humans, particularly the inner limiting membrane during degeneration, could impact transduction efficiency in intravitreal injections in humans^79^. Importantly, we found that AAV-RARa-VPR promotes cone survival following both intravitreal and subretinal injection in mice, providing flexibility when determining the optimal route of administration in clinical settings^80^. Intravitreal administration is particularly attractive considering its minimally invasive nature, reduced procedural cost, and ability to spread across the entire retina. In comparison, subretinal administration represents an established route for retinal gene therapy, as demonstrated by the clinical success and regulatory approval of voretigene neparvovec-rzyl, an AAV-based gene therapy for treatment of Leber Congenital Amaurosis (LCA)^81^. Further testing in large animal models will be necessary to determine the most efficacious administration route.

An additional observation in this study is the presence of discrete islands of cones in the peripheral retina of a human retina donor diagnosed with RP. Islands of peripheral vision have been described in patients with advanced RP, raising the possibility that these spatially restricted populations of surviving cones contribute to sparse residual visual function^34,44,45^. Indeed, our previous work demonstrated an enrichment of *ALDH1A1*, an RA synthesis enzyme, in unaffected human peripheral retina^42^. This further suggests regional differences in RA signaling may not be exclusive to the mouse retina and that endogenous RA signaling may contribute to the survival of peripheral cones in patients with RP. Characterization of the RA pathway activity in additional donor samples may provide insight into the mechanisms underlying regional differences in susceptibility to photoreceptor degeneration. Lastly, correlating the spatial distribution of surviving cones with premortem visual field maps, when available, could help establish the functional significance of these discrete peripheral cone islands.

Together, our findings demonstrate that AAV-mediated activation of RA signaling in Muller glia promotes prolonged cone survival across genetically distinct models of secondary cone degeneration. While visual function remains to be investigated, the presence of the cone cell bodies and their synaptic architecture may provide opportunities for therapeutic reactivation. As approaches to restoring light sensitivity in the degenerating retina continue to advance, strategies that maintain neuronal populations and circuitry become increasingly important. In summary, we have developed a novel AAV to activate RA signaling in Muller glia that can promote cone survival in multiple genetically distinct models of RP, providing a foundation for the development of gene-agnostic therapeutic strategies to preserve cone photoreceptors in RP.

## MATERIALS AND METHODS

### Mouse strains

All animal procedures and protocols were approved by the Mass Eye and Ear Animal Care and Use Committee under protocol number 2023N000037. All studies conform to federal and local regulatory standards. Mice were housed on ventilated racks on a standard 12 h light-dark cycle. Wild-type C57BL/6J (Catalog #027) and FVB (rd1; Catalog #207) mice were purchased from Charles River Laboratories. Rd10 mice were purchased from The Jackson Laboratory (cat #004297). *Rho*^G188R^ and *Nmnat1* mice were generously shared by Dr. Paul Park at Case Western Reserve University and Dr. Eric Pierce at Massachusetts Eye and Ear, respectively. Both males and females were used for this study. All retina degeneration mouse lines were housed within *±* 2 rows in their respective racks to control for light exposure. For tissue harvest, mice were euthanized with CO_2_ and cervical dislocation.

### Plasmids

Newly generated plasmids for AAV production (AAV-GFAP-RARa-VPR) have been deposited to Addgene.

### AAV production

HEK293T cells were seeded onto five 15 cm plates (Corning cat. #430599) and grown in 10% FBS/DMEM/PS media (Thermo Fisher Scientific, cat. #A5256801, cat. #11995065, cat. #15140163). At 90% confluency, the cells were transfected using 340 *µ*L of polyethylenimine (PolyScience, cat. #24765–100, diluted to 1 mg/mL) with the following DNA plasmids: 35 *µ*g of AAV2/7m8-Rep/Cap (Addgene, #64839), 35 *µ*g AAV-GFAP-GFP vector, 100 *µ*g of pPlus AAV Helper (Sartorius, cat. #101000182). The cells were incubated in DMEM/PS for 24 hr. Then, the media was changed to DMEM without serum for 48 hr. Next, the cells and media were collected 72 hours after the media change and centrifuged at 1000 xg for 5 min at room temperature (RT). The cell pellet (1) and the media (2) were separated for downstream processing. (1) The cell pellet was resuspended in 10 mL of lysis buffer (150 mM NaCl, 20 mM Tris-HCl pH 8.0) and underwent 3 x freeze-thaw cycles between a dry ice/ethanol bath and a 37°C water bath. 10 *µ*L of 1 M MgCl2 and 2 *µ*L of 25,000U/mL Benzonase (Millipore Sigma, cat. #E1014) were added and incubated at 37 °C for 15 min. It was then centrifuged at 3,800 xg for 20 min at 4 °C, and the supernatant was collected. (2) The media was filtered through a 0.45 *µ*m CA filter (Corning, cat. #430768). NaCl (to 0.4 M) and PEG8000 (to 8.5% w/v, Research Products International, cat. #P48080) were added over a period of 1.5 hr with stirring at 4 °C. It was then centrifuged at 7,000 xg for 10 min at 4 °C, and the supernatant was discarded. The supernatant from (1) was added, and the viral pellet was resuspended. This solution was overlaid on top of a gradient (17%, 25%, 40%, 60%) of Iodixanol (Millipore Sigma, cat. #D1556) and ultracentrifuged at 44,000 rpm (Beckman Coulter VTi50) for 1.5 hr at 16 °C. The viral fraction in the 40% gradient was harvested with an 18-gauge needle, and PBS was added up to 15 mL. The solution was transferred to an Amicon tube with a centrifugal filter (Millipore Sigma, cat. #UFC910024) and centrifuged at 1,700 xg for 15 min at 4 °C. This process was repeated three times with fresh PBS. At the end of the PBS washes, the remaining viral volume (∼100 *µ*L) was collected and titered. AAV-GFAP-RARa-VPR was prepared by the Gene Transfer Vector Core facility at Mass General Brigham.

### AAV Titering

AAV titers were determined using a PicoGreen-based fluorescence assay adapted from Piedra et al^82^. Briefly, purified viral samples were incubated in PicoGreen lysis buffer containing 20 mM Tris-HCl (pH 7.4), 200 mM NaCl, and 0.2% SDS at 70 °C for 1 hr, followed by gradual cooling to 25°C. Unlysed viral samples were prepared in parallel as controls. A standard curve was generated using serial dilutions of bacteriophage lambda DNA provided in the Quant-iT PicoGreen dsDNA assay kit (Thermo Fisher Scientific, cat. #P7589). Samples and standards were incubated with PicoGreen reagent diluted 1:200 in 1x TE buffer for 5 minutes in the dark. Fluorescence was measured using a microplate reader with excitation and emission wavelengths of 485 and 535 nm, respectively. Viral genome concentrations were calculated by comparison with the lambda DNA standard curve.

### AAV Injection

All AAV injections were performed between P5 and P6. Briefly, glass needles were created by pulling capillaries (FHC, cat. #27-30-0) using a needle puller (KOPF, Model 730). The glass needles were beveled on two edges with a microgrinder (Narishige, cat. #EG-402). 10 *µ*L of AAV was prepared with 0.5 *µ*L of 2.5% FastGreen (Millipore Sigma cat. #F7252). Mouse pups were anesthetized by cryoanesthesia on ice. A small skin incision was made by a 30-gauge needle and the eye was exposed. Intravitreal injections were performed by inserting the beveled glass needle through the sclera into the vitreous space. A Femtojet 4i pressure injector (Eppendorf, cat. #5252000021) was used with the following setting: 300 Pa, 3 s. For subretinal injections, the beveled glass needle containing the DNA plasmid was inserted through the sclera into the subretinal space, and the DNA solution was injected. The eyelids were then closed with a cotton applicator. Per eye, approximately 1uL was delivered, 0.5uL of AAV-RARa-VPR, 1.74 x 10^13^ vg/mL and 0.5uL of AAV-GFP, 1.93 x 10^13^ vg/mL (or PBS).

### Retina Cryosectioning

Eyes were enucleated, and the retinas (with the lens) were dissected in PBS. The retinas were fixed in 4% PFA (Thermo Fisher Scientific, cat. #28908) for 20 min at RT. For SABER FISH experiments, it was critical to use a freshly opened PFA ampule for fixation. After 2 x washes with PBS, the lens was removed. The retina was incubated in 30% sucrose/PBS (Fisher Chemical, cat. #S5-500) until the tissue sank to the bottom (1-2 hours). The tissue was embedded in 50%/15% OCT/Sucrose solution (100% OCT mixed with 30% sucrose, equal parts, Sakura, cat. #4583) in a cryomold (Sakura, cat. #4565). The retinas were snap-frozen in dry ice/ethanol slurry and kept at –80°C. The retinas were cryosectioned at 30 *µ*m thickness and mounted onto Superfrost Plus slides (Thermo Fisher Scientific, cat. #22037246). The slides were stored at -80°C.

### Immunostaining

Slides were washed with PBS for 5–10 min to remove the OCT on the slides prior to blocking. Whole mouse retinae for flatmount processing were fixed in 4% PFA for 20 minutes, washed three times in PBS, and blocked for 1 hour at room temperature. Blocking was performed in PBS with 4% normal donkey serum, 0.3% BSA, and 0.3% Triton X-100. Cone arrestin (Millipore AB15282) was used at 1:1000; Rho 1D4 (Abcam AB5417) was used at 1:1000; GFP (Aves Lab GFP-1020) was used at 1:3000; S-opsin was used at 1:1000 (Rockland, cat. #600-101-MP7), Rbpms (Sigma ABN1362) was used at 1:100 overnight at 4C for mouse retina. Human retina followed the same protocol but were incubated in Arr3 (Novus, cat. #NBP1-37003 (flatmount petal #1); or Novus, cat. #NBP2-41249 (flatmount petals #2 and #3)). Retinae were washed 3 times in PBS and incubated with secondary antibody for 1 hour at room temperature. We used donkey anti-rabbit (Thermo Fisher, cat. #A-31572), donkey anti-mouse (Jackson Immuno, cat. #715-545-151), donkey anti-goat (Jackson Immuno, cat. #705-585-003) and donkey anti-chicken (Jackson Immuno, cat. #703-545-155) at 1:750. They were then washed twice with PBS followed by DAPI at 1:1000 in PBS. Retina were flatmounted in Fluoromount-G reagent (SouthernBiotech 0100-01) with No. 1.5 coverslips (VWR, cat. #48393-241).

### Single Molecule FISH

SABER FISH was used for RNA FISH on retinal sections^52^ immediately following DAPI addition from the immunostaining protocol (see Immunostaining section above). Subsequently, sections were completely dried, and an adhesive chamber (Grace Bio-Labs, cat. #621502) was placed to encase the sections. The samples were incubated twice in 1x PBS for 1 min each. The PBS was removed, and the samples were incubated with pre-warmed (43 °C) 40% wHyb (20x SSC (Thermo Fisher Scientific, cat. #15557044), 40% deionized formamide (MilliporeSigma, cat. #S4117), 10% Tween-20, diluted in UltraPure Water) for 30 min at 43 °C. The 40% wHyb was removed, and the samples were incubated with 100 *µ*L of pre-warmed (43 °C) Probe Mix (1 *µ*g of probe per gene, 96 *µ*L of Hyb1 solution (2.5 x SSC, 50% deionized formamide, 12.5% Dextran Sulfate (MilliporeSigma cat. #D8906), 1.25% Tween-20), diluted up to 120 *µ*L with UltraPure Water) and incubated 16–48 hr at 43 °C. The samples were washed twice with 40% wHyb (30 min/wash, 43 °C), twice with 2 x SSC (15 min/wash, 43 °C), and twice with 1x PBS (5 min/wash, 37 °C). The samples were then incubated with 100 *µ*L of Fluorescent Oligonucleotide Mix (100 *µ*L of PBS, 2 *µ*L of each 10 *µ*M Fluorescent Oligonucleotide) for 10 min at 37 °C. The samples were washed three times with PBS at 37 °C for 5 min each and counterstained with DAPI (Thermo Fisher Scientific, cat. #D1306; 1:50,000 of 5 mg/mL stock solution in PBS). The oligo sequences for the probes (*Cyp26a1)* are in Supplementary File 1.

### Image Acquisition

Fluorescent flatmount images were acquired with a Nikon Eclipse 90i wide-field microscope on the 10X objective. Fluorescent retina section images were acquired with an SP8 Leica confocal microscope and 488, 561, and 640 laser lines. Nikon Elements Acquisition Software was used for image acquisition, and Fiji or Affinity Photo 2 was used for image analysis. Levels were adjusted on flatmount images for cone visualization, and the same settings were used on both experimental and control littermates. Brightness and contrast were adjusted in confocal images of retinal sections to improve visualization in the figures.

### Cone Quantification

Central cones (CAR-positive cells) were quantified on widefield images at the plane of the cone cell bodies. In Affinity Photo 2, squares (105,625um^2^ each) were positioned on each of the four retinal petals at 20% of the distance from the optic nerve head to the peripheral retinal edge, such that four random, but equally spaced, locations near the optic head were sampled without bias. For subretinal quantification, CAR and GFP images were stacked in Affinity Photo 2, with only the GFP layer visible. A circle (996 *µ*m radius) was centered above the optic nerve head and used to crop the flatmount. Using the Paintbrush tool, GFP+ regions were traced. The GFP layer was then removed, and the CAR image was cropped to the shape, and cells were quantified. The cones were counted by a blinded investigator using the Cell Counter function in Fiji. The total number of cones for each retina was normalized to the area. For all comparisons between conditions, littermates were used to account for litter-to-litter variability.

### RNA Isolation

RNA was extracted from individual TRIzol (Invitrogen, cat. #15596026) preparations using a phenol-chloroform extraction. Each preparation contained 1 retina. Samples were first dissociated by pipetting the retina and TRIzol vigorously. A 1:4 volume of chloroform (Sigma, cat. #372978) was then added to each sample and incubated at room temperature for 3 min, followed by centrifugation at 12,000 *g* at 4°C for 15 min. The aqueous layer was then transferred to a siliconized Eppendorf tube, followed by the addition of 1.5 uL GlycoBlue (Invitrogen, cat. #AM9515) and 500 mL isopropanol (Sigma, cat. #190674). Samples were incubated at room temperature for 10 min followed by centrifugation at 12,000 *g* at 4°C for 15 min. Samples were then washed twice with ice-cold 80% ethanol (Sigma, cat. #459836) to remove salts, resuspended in DEPC H_2_O, and the concentration was determined using RNA ScreenTape Analysis on a TapeStation (Agilent Technologies, cat. #5067-5576).

### qRT-PCR

cDNA was made from 800 ng of RNA using the High Capacity cDNA Reverse Transcription Kit (Thermo Fisher Scientific, cat. #4368814). cDNA was loaded onto a MicroAmp Optical 96-Well Reaction Plate with Barcode (Applied Biosystems, cat. #4306737) with SYBR Green Master Mix (Thermo Fisher Scientific, cat. #C14512) and run on a QuantStudio Real-Time PCR using Software v1.3. Primer sequences can be found in Supplementary Table 1.

### Transmission Electron Microscopy

Eyes selected for TEM were immersion-fixed with half-strength Karnovsky’s fixative (2% paraformaldehyde + 2.5% glutaraldehyde, in 0.1 M sodium cacodylate buffer, pH 7.4; Electron Microscopy Sciences) at room temperature, carefully dissected to obtain the ocular posterior segment, then stored in fixative under refrigeration. After fixation, samples were rinsed with 0.1 M sodium cacodylate buffer, post-fixed with 2% osmium tetroxide in 0.1 M sodium cacodylate buffer for 1.5 hours, *en bloc* stained with 2% aqueous uranyl acetate for 30 minutes, then dehydrated with graded ethyl alcohol solutions, transitioned with propylene oxide and resin infiltrated in EMBED812 epoxy resin (Electron Microscopy Sciences) utilizing an automated EMS Lynx 2 EM tissue processor (Electron Microscopy Sciences). The processed samples were oriented in EMBED812 epoxy resin inside flat silicone molds and polymerized in a 65°C oven for 48 hours. Semi-thin sections were cut at 1-mm thickness and stained with 1% toluidine blue in 1% sodium tetraborate aqueous solution and Permount coverslipped on glass slides then scanned using a Hamamatsu Nanozoomer (Hamamatsu Photonics) for assessment and ultrathin region-of-interest localization. Ultrathin sections (∼80 nm) were cut from each sample block using a Leica EM UC7 ultramicrotome (Leica Microsystems) and a Diatome ULTRA diamond knife (Diatome), then collected using a loop tool onto either 2x1 mm, single slot formvar-carbon coated or 300-mesh uncoated copper/rhodium grids (Electron Microscopy Sciences) and air-dried. The ultrathin sections on grids were stained with aqueous 2% uranyl acetate and Sato’s lead citrate stains using a modified Hiraoka grid staining system (Electron Microscopy Sciences). Grids were imaged using an FEI Tecnai G2 Spirit transmission electron microscope (FEI, Hillsboro) at 80 kV interfaced with an AMT XR41 digital CCD camera (Advanced Microscopy Techniques) for digital TIFF file image acquisition. TEM images of the assessed and digital images were captured at 2k x 2k pixels, 16-bit resolution.

### Statistics and Reproducibility

Mice of both sexes were randomly selected for analyses. Images were anonymized for scoring. There were no instances in which repeat litters yielded conflicting results, suggesting reproducibility of our experiments. GraphPad Prism 11 software was used to calculate statistical measures. No data were excluded from the analyses. In the rd1 experiments, within each litter, mice were randomly distributed between AAV-GFP and AVA-RARa-VPR treatment groups. Central cone densities were compared between treatment groups at each age. Statistical comparisons for rd1 mice were performed using a two-way ANOVA followed by Tukey’s multiple comparisons test. For all other mouse models, statistical comparisons were performed using unpaired *t*-test.

### Human Retina Samples

The donor sample was procured from Lions Gift of Sight in Saint Paul, Minnesota (MGB Not Human Subject Research Determination #3552). The donor was a 92-year-old female with a confirmed diagnosis of RP and documented legal blindness. The medical history included acute systolic and diastolic congestive heart failure, severe aortic stenosis, volume overload, hearing impairment, and generalized muscle weakness. No history of diabetes was reported. Before fixation, the retina was dissected from the RPE and fixed in 4% PFA for 20 minutes, rinsed in PBS, and shipped overnight to Mass Eye and Ear on ice.

## Acknowledgments

We would first like to express our sincere gratitude to the human tissue donors and their families for their generous contributions. We would also like to thank the Lions Gift of Sight for their collaboration and continued support. We would like to thank the members of the Amamoto Lab and the Ocular Genomics Institute for insightful discussion.

## Author Contributions

Conceptualization: V.H. and R.A.; Methodology: V.H., S.F., R.P., S.M., S.D., R.A.; Formal analysis: V.H., R.P., R.A.; Writing – original draft: V.H.; Writing – review & editing: V.H., R.A.; Supervision: R.A.; Funding acquisition: V.H., R.P., R.A.

