## Supplemental Figures for "AAV-based Retinoic Acid signaling activator promotes cone photoreceptor survival in mouse models of Retinitis Pigmentosa"

### Supplementary Files

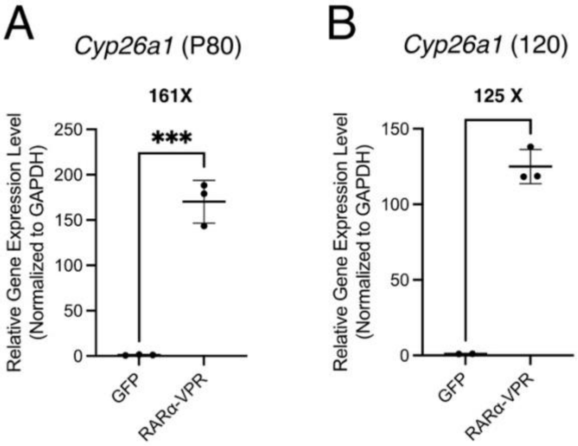


**Figure S1: Activation of the RA signaling pathway by AAV-RARa-VPR persists in rd1 mice.** (A) Column scatter plot displaying relative expression of *Cyp26a1* in AAV-GFAP-GFP (left) and AAV-RARα-VPR (right)-treated rd1 retinas at P80, measured by qRT-PCR and normalized to *Gapdh* (~161-fold induction) (unpaired two-tailed *t*-test, **$P<0.001$). (B) Column scatter plot of displaying relative expression of *Cyp26a1* in AAV-GFAP-GFP-and AAV-RARα-VPR-treated retinas at P120 (~125-fold induction).

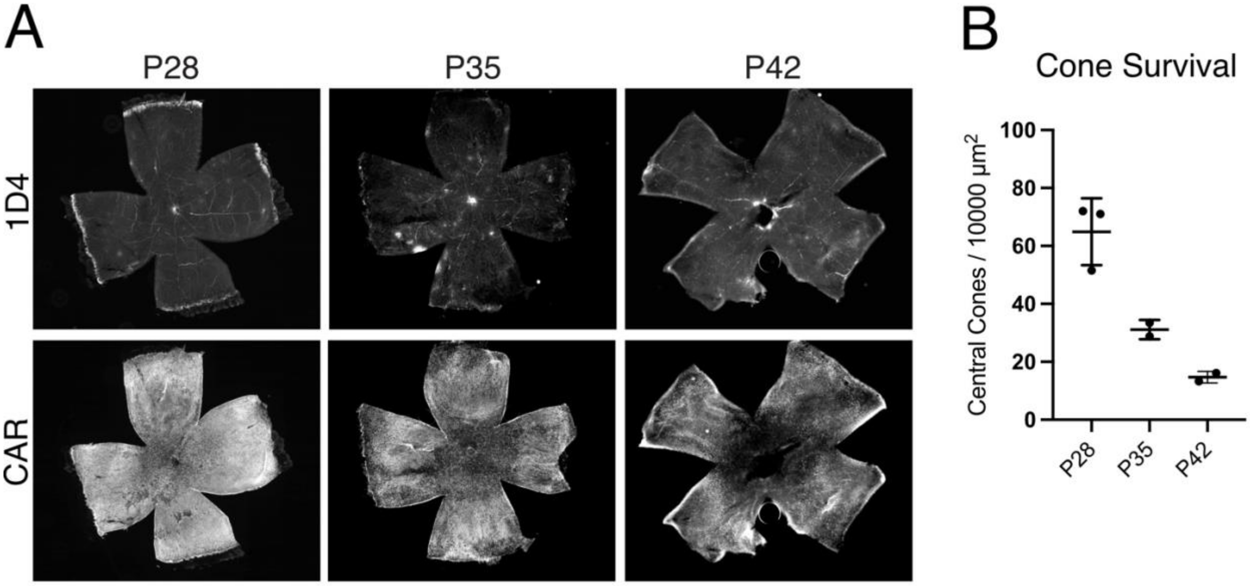


**Figure S2: Photoreceptor degeneration kinetics of the $Rho^{G188R/G188R}$ mouse.** (A) Representative retinal flatmount immunofluorescence images from $Rho^{G188R/G188R}$ mice at P28, P35, and P42 with antibodies against 1D4 (top) or CAR (bottom). (B) Quantification of central cones normalized to area. Data are presented as mean ±SD, with individual dots representing biological replicates.
